# Hybrid electrogenesis supports signal multiplexing in weakly electric fish

**DOI:** 10.64898/2026.12.04.771210

**Authors:** Pedro A. Aguilera, Alejo Rodríguez-Cattáneo, Melanie Nuesch, Bruno Pannuncio, Angel A. Caputi

**Affiliations:** Department of Integrative and Computational Neurociences. Instituto de Investigaciones Biológicas Clemente Estable (IIBCE). Montevideo, Uruguay

**Keywords:** Keyboards: Neuroelectrogenesis, Gymnotiformes, Signal encoding

## Abstract

Multiplexing diverse signals within a singular carrier facilitates interference-free information sharing among multiple users. This phenomenon is exemplified by electric fish, which emit self-generated electric fields conveying both exploratory and communicative signals. Here we show that an early component of the fish s discharge resists curarization and originates precisely where silver impregnation identifies expansions of electromotor axons, thereby indicating a neuro-electrogenic nature. Although this component temporally overlaps with a myogenic component of opposing polarity, modeling reveals that such opposition potentiates a spatial filtering process which fine-tunes the balance between components causing distinct stimuli on the sensory mosaics of the emitter and its neighbors. Since electroreceptors are exquisite sensitive to the time course of sensed stimulus, this mechanism contributes to the discrimination between exploratory and communication signals.

## Introduction

Active sensing constitutes the most prevalent mechanism underlying perception. The term active refers to the actions of the exploring animal. These actions may be exerted either on the own sensory system (as adapting the hand shape, moving the eyes, or tuning the response of the cochlea) or generating and orienting the energy field acting on the environment and subsequently generating the sensory stimulus (typically occurring in touch, but also expressed in echosensory and electrosensory systems, Caputi, 2004). This last form of action may be combined with the generation of communication signals. Unveiling the mechanisms of separation between reafference and communication signals embedded in the same carrier is an essential step for understanding perception in these systems.

Pulse emitting Gymnotiformes are ideal models for this purpose. They are distinguished by generating complex electric fields which convey signals mediating spatial exploration and intraspecific communication (Moller, 1995).. The polarization of the surrounds caused by the field generates signals informing on the location and characteristics of nearby objects (Lissmann and Machin, 1958). Polarized objects act as virtual sources that perturb the emitted field (Lissmann and Machin, 1958). The weighted sum of these perturbing fields at the fish’s integument constitutes a series of discrete superposition images—one for each emitted pulse—comprising spatiotemporal patterns of transcutaneous currents (Caputi and Budelli, 2006). The time course of the transcutaneous potential difference is locally transduced and encoded by discrete electroreceptor organs. In the perioral region, the sensory mosaic is characterized by a significant peak in electroreceptor density (Castelló et al., 2000) and the presence of two electroreceptor subtypes that respond distinctively to the time course and amplitude of the transcutaneous field evoked by each emitted pulse (Caputi and Aguilera, 2019). This extensive spatial sampling ensures high spatial resolution, while the diversity of receptor subtypes facilitates a form of “color electroperception” when objects modulate the temporal dynamics of the local transcutaneous field (Aguilera and Caputi, 2003). Consequently, the perioral region has been characterized as an electrosensory fovea (Castelló et al., 2000). Conversely, the trunk region exhibits a substantially lower density of a single electroreceptor type and has been compared to the peripheral region of the visual retina (Caputi and Aguilera, 2020). The species-specific temporal profile of the relatively distant field mediates the recognition of conspecific sex and species (Hopkins, 1988, 2005; Waddell and Caputi 2020, 2021), while its directional properties facilitate electrotaxic navigation, which underlies the localization of conspecifics (Waddell and Caputi 2020, 2021). Therefore, the waveforms of the received pulses are critical for evaluating polarized objects and also for detecting and identifying a conspecific.

Each of these pulses are triggered by the discharge of a singular pacemaker command that drives the activation of different regions within the electric organ in a fast sequence (Caputi et al., 1989; Caputi, 2023). These regional discharges are spatially filtered by the internal tissues of the organism (Caputi and Budelli, 1995)., and their subsequent summation within the aquatic medium results in local discharges being integrated into a unified electric field (Caputi and Aguilera, 2020. Pedraja et al., 2014). Owing to its complexity, this field is perceived differently by the generating individual and its conspecifics, thereby functioning concurrently for both object probing and communication (Aguilera et al., 2001).

Certain species within a clade of Gymnotidae, specifically *Gymnotus carapo* from Surinam and *Gymnotus sylvius* from Argentina (Rodríguez-Cattáneo et al; 2008,2013) exhibit an early positive component in head-to-tail recordings (designated as V_1c_ Rodriguez-Cattáneo et al; 2008, or P_-1_ Crampton 2006). This component originates at the demarcation between the middle and caudal thirds of the body Fig. 1A, top trace, arrow) and occurs simultaneously with an abdominally generated early negative component (V_1r_, Fig. S1) and precedes the sharp negative component (V_2_) at the caudal limit of its generation field. The simultaneous coexistence of components of opposite polarity, V_1r_ and V_1ct_, generated tens of centimeters apart, is counterintuitive: it represents an apparent metabolic cost and, more puzzling, the head-negative V_1r_ and head-positive V_1ct_ might be expected to partially cancel, degrading the reafferent signal used for exploration. This raises the question of how -and why- such opposing sources are co-expressed without compromising their respective functions.

**Fig. 1.**
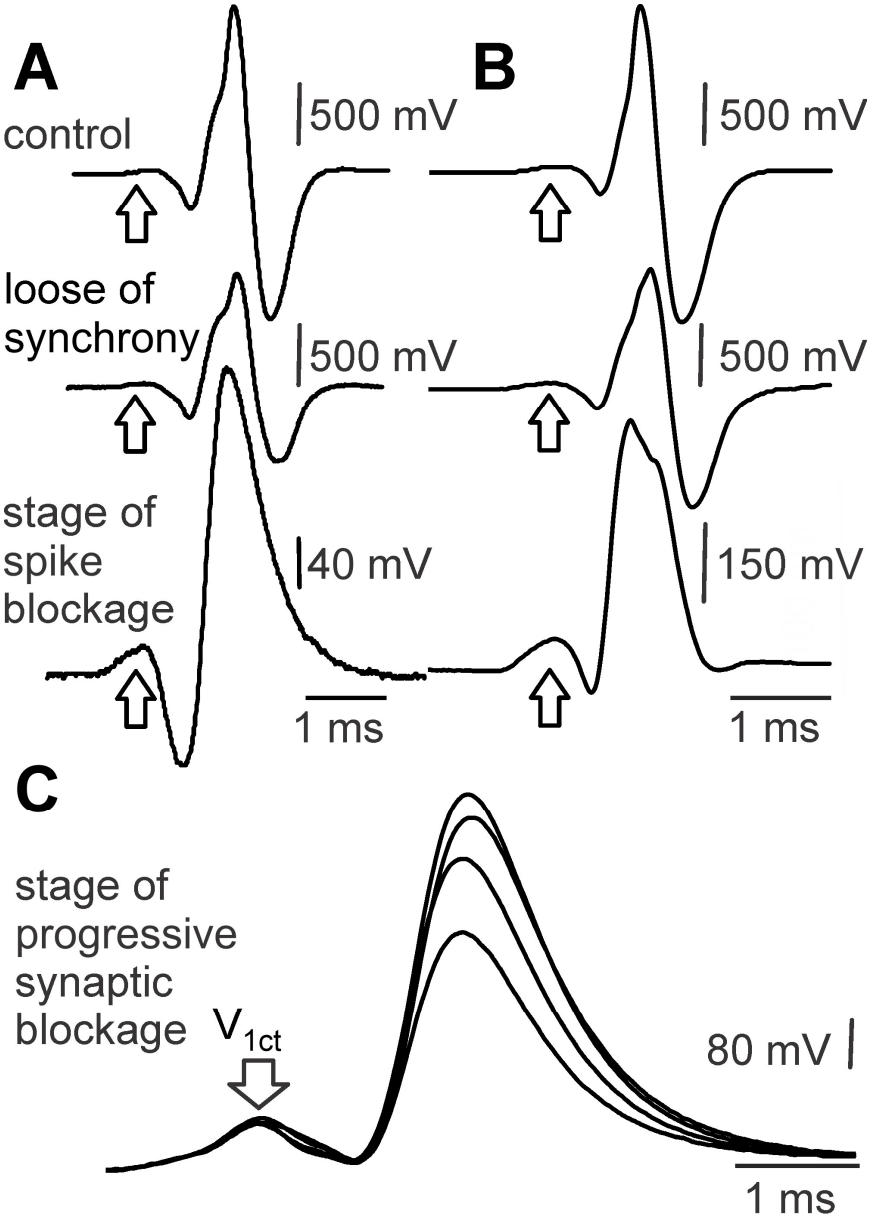
V1_ct_ exhibits resistance to curarization. **A and B)** Different sequential stages of the effects exerted by gallamine on the local electromotive force waveform, recorded from the air gap *(13)* encompassing the generation site of V_1ct_ in two different specimens of *G. sylvius*. **C)** The four superimposed traces illustrate the stability of the V_1ct_ component (indicated by the arrow), whereas a progressive reduction in the end-plate potential, corresponding to the electrocyte response, is observed during the final stage of the experiment.

## Methods

This article reports non-published data obtained in previous studies and qualitative computational modeling of the electric field using a simple finite element procedure. Most of the experimental approaches were described in detail in previously published articles (Caputi et al; 1989; Caputi and Aguilera, 1996; Rodriguez-Cattáneo et al., 2008, 2013)*. Gymnotus sylvius* specimens were obtained from local dealers in Argentina and *Gymnotus carapo* were captured from rainforest streams in northern Surinam, approximately 5° north of the equator. In both cases specimens were taxonomically identified by Dr. William G. R. Crampton. Experimental protocols were approved by the Instituto de Investigaciones Biológicas Clemente Estable (Comisión de Bioética 001/03/2011) and the University of Central Florida Institutional Animal Care and Use Committee (protocol no. 06-33W). They also followed the guidelines of the Comisión Honoraria de Experimentación Animal (Universidad de la República, Uruguay), the Society for Neuroscience and the International Guiding Principles for Biomedical Research Involving Animals. Regarding the model, we choose to use a simple simulation procedure because it provides a conceptual approach clear for a wide range of non-specialist readers.

### Field recordings

Electric organ discharges (EODs) were characterized in 10 specimens of *G. sylvius* and 4 specimens of *G. carapo.* Subjects were positioned at rest within a net pen centrally located between the narrow faces of a rectangular plastic tank (dimensions: 45 x 25 cm; water depth: 4 cm; conductivity: 200 µS/cm; temperature: 24^°^C). The net was tailored to the body length of each specimen to minimize movement. For head-to-tail recordings, the potential difference generated by the EOD was measured using two insulated copper wires with exposed tips. These electrodes were positioned centrally on opposing narrow faces of the tank, aligned with the cephalic and caudal regions of the emitting fish. For near-field recordings designed to evaluate the stimulus produced by an emitting fish upon its own or a conspecific’s electrosensory mosaic foveal region, a two-electrode probe aligned with the longitudinal axis of the fish was utilized (Caputi et al;, 1989; Caputi and Aguilera, 1996; Rodriguez-Cattáneo et al., 2008, 2013). Electrodes were interfaced with differential amplifiers (AM Systems 1800), and the resultant signals underwent bandpass filtering (10–10,000 Hz). Gain was adjusted (×100 or ×1,000, as appropriate) prior to digitization at a minimum sampling rate of 20 kHz per channel.

### Regional electromotive force under a partial curarization conditions

To avoid overuse of curare only two specimen of *G. sylvius,* with a total length of 29 and 34 cm long, were examined under partial curarization and anesthesia induced by etomidate (3–5 mg·l^⁻¹^) added to the gill-perfusing water. The experiment was designed to verify the hypothesis that V_1ct_ remains constant under curarization, whereas the remainder of the discharge undergoes progressive modification until it attains an end-plate potential configuration, as observed in other species. For this objective, the air gap method was employed. This method was originally developed for the analysis of the electromotive force of *Electrophorus electricus,* (Cox and Coate, 1938). Variants of this recording procedure enables the investigation of distinct segments of the fish’s body and the calculation of both the electromotive forces and internal resistances of the corresponding equivalent sources through the application of Thévenin’s theorem Caputi et al., 1989, 1993). Subsequently, the caudal halves of the bodies were aerially suspended using two nylon bands, positioned at 50% of the body length and at the caudal extremity, respectively. The potential difference measured between two electrodes, situated at 70% and 75% of the total body length from the rostral pole, served as a robust estimator of the electromotive force generated within the specific anatomical region encompassed by the electrodes. Under these experimental conditions, the effects of 0.25 µg/g (I/P) of gallamine on the electromotive force originating from the explored region were investigated over a two-hour period. Upon completion of the experiments, the animal was euthanized via 2 mg of pentobarbital I/P until the cessation of electric organ discharge, respiratory activity, and cardiac beat.

### Anatomical analysis of the electric organ using Cajal’s photographic technique

To investigate the anatomical structure of the transition region between the central and caudal portions of the body in *G. sylvius*, 1–2 cm longitudinal pieces obtained from this region. These specimens were fixed and decalcified according to the classical method described by Cajal and De Castro (1933). This was followed by silver impregnation via immersion in 1.5% AgNO3 at 37°C. When the specimens attained a tobacco-like coloration, the silver was reduced using a formaldehyde -hydroquinone mixture and finally embedded in a epoxy resin. Samples were sectioned longitudinally in slices of about 100 µm thick and observed and recorded digitally in a light transmission microscope.

### Finite element modeling was employed to simulate the electrical potential and current fields

The simulation domain was discretized into cubic elements, each characterized by a side length of 1 cm. Every element was assumed to possess a uniform and isotropic conductivity of 200 µS/cm, excluding those representing the fish. Subsequently, a lattice network, featuring a node at the center of each cube to simulate the surrounding medium, was modeled as a three-dimensional framework. This framework consisted of six equivalent 5000 Ohm resistors between adjacent nodes, with the exception of the simulated fish bodies, where the cubes were anisotropic having a lateral resistance of 2500 Ohms plus a variable component contingent upon the fish’s geometry and the specific conductivity of its skin. The anisotropy of the cubes corresponding to the fish’s body originates from their varying longitudinal resistance, which was simulated as the internal resistance of the local equivalent source. Furthermore, these components incorporated an electromotive force corresponding to values experimentally measured in previous studies (Rodriguez-Cattáneo et al, 2008, 2013). To calculate local electromotive forces, the experimental data were resampled and smoothed to derive values corresponding to a one-centimeter increment of the specimen’s length. The computational analysis was performed in accordance with Kirchhoff’s laws. Based on the principles that the algebraic sum of currents at a node is zero and that the potential difference between two nodes equals the sum of the electromotive force and the product of current and resistance, a system of 2582 linear equations was formulated. Specifically, one equation was assigned to each node, with one exception, to prevent matrix singularity. This system of equations was computationally solved using a mldivide routine. Given that the potential map produced by this procedure is inherently ambiguous, the voltage differences between adjacent nodes were calculated (see details in Caputi et al., 1998). Utilizing the maximum and minimum values of calculated voltages at the temporal point where the broad abdominal V_1r_ competes with the caudally generated V_1ct_ a normalized potential field was calculated. However, taking into account electric potential ambiguity, (a single electric field can be derived from an infinite set of potential fields) an initial simulation focused on the voltage difference (i.e., a proxy of the local field) or the potential difference between distal points along the longitudinal axis of the emitter. These calculations focused on foveal region of either the emitter or of a second specimen, which was positioned parallel and oriented in both directions relative to the emitter head. In this instance, the complete electromotive force pattern was employed. Pearson’s correlation analysis demonstrated the accuracy of this simplified model when compared against recorded local field potentials and the “head-to-tail recordings” typically utilized in taxonomic research also reported in this study. Furthermore, the current flow across each resistor was investigated during these experiments. A current vector was calculated for each node and represented in a dual format. The magnitude of each vector is depicted in the figures as a pixel within a color map corresponding to a plane in the scene, while the vector directions are indicated by unitary arrows. This “current field” is qualitatively equivalent to the electric field within the network region representing a homogeneous and isotropic aqueous environment. Inter-nodal currents were determined by calculating the quotient of the potential difference between consecutive nodes and the inter-nodal resistance. Finally, to conceptually illustrate how the fish body functions as a spatial filter that exerts differential effects on electromotive forces located in distinct body regions, the “current fields” generated by single sources positioned either within the abdomen or at the putative origin of V_1ct_ were calculated and compared to the “current field” generated by the simultaneous action of both sources.

## Results and Discussion

### Evidences supporting a neural origin of V_1ct_

It is usually thought that in pulse Gymnotiformes these waveforms are generated exclusively by the synaptic activation of myogenic syncytia that generate synchronized yet regionally distinct waveforms along approximately 90% of the body (Caputi, 2023). This mechanism is different from neural electrogenesis implemented by the synchronous discharge of terminal enlargements of peripheral axons of spinal electromotor neurons lacking peripheral targets exhibited by the family Apteronoptidae (Waxman et al., 1972). However, the fact that V_1ct_ occurs at the caudal region about more than 15 cm caudal to the pacemaker implies a very rapid process of generation compared to the activation speed of other well stablished myogenic components. A similar but smaller deflection not significantly represented in intact fish --but that can be observed under curarization--is caused by the activity of the posterior electromotor nerve in other *Gymnotus* (Caputi and Aguilera, 1996). This suggests a neural origin for V_1ct_. This hypothesis was pharmacologically tested based in the well-established principle that neuronal activity remains largely unaffected by curare-mimetics (Taylor, 1986). Curare resistance is a necessary condition for affirming neurogenic nature of V_1ct_ and a sufficient condition for ruling out the alternative myogenic nature. Thus, in the absence of other probable alternative, the hypothesis of neurogenic nature was empirically tested in *G. sylvius* by recording the local electromotive force at the generation site of V1ct under conditions of partial curarization induced by gallamine (0.25 µg/g I/P) in anesthetized fish with a drug that does not alters the electromotive force pattern (etomidate 3-5 mg. l^−1^ in perfusion water). Two specimens were used to minimize the number of animals studied under curarization in agreement with the ethical accepted rules for animal research.

Curarization provoked a substantial diminution of all postsynaptic electrocyte responses while preserving the integrity of V_1ct_ (Fig. 1). Consistent with analogous observations in *G. omarorum* (Caputi et al, 1989; Caputi and Aguilera, 1996), the process of curarization progressed through three distinct stages. The initial stage was characterized by a broadening of the temporal course, which is presumably attributable to an increase in electrocyte spike latencies subsequent to the reduction of postsynaptic potentials (Fig. 1A and B middle traces. The second stage is characterized by the desynchronization of the electric organ discharge, manifested through the presentation of changing waveforms (Fig 1 B bottom trace). Third, upon complete inhibition of spike activity, the local signal approximates the summation of a small negative and a large positive component, whose shapes are compatible with end-plate potentials exhibiting distinct amplitudes, timing, and polarities (Fig 1A bottom trace, and Fig.1C). This complex was preceded by a positive deflection corresponding in time with V_1ct_. The amplitude of V_1ct_ remained constant even though the amplitude of the subsequent complex was reduced over time. By the end of the experiment, the negative component was completely overcome, and the positive was reduced to more than half the amplitude at the beginning of this third stage.

### Anatomical substrate of a neural electrogenic source

The local profile observed at the last stage of curarization resembles that observed in other species. In *G. omarorum* simultaneous recordings showed that the potential preceding to the end-plate potential like component corresponds to the activity of the posterior electromotor nerve innervating the tail region Caputi and Aguilera, 1996). This analogy motivated the inquiry about whether the clade under the present study show nerve structures similar to those exhibited by Apteronoptidae.

Consistent with this prediction, ovoid axonal enlargements (measuring 120-150 mm along the fiber and 80 mm in diameter) found in silver-impregnated material within the posterior electromotor nerve of *G. sylvius* lent further credence to the hypothesis positing a neural origin for this component (Fig. 2A-B). Fine fibrillar structures and central accumulations of argentophilic material are frequently found within these enlargements. These axonal specializations (marked by downward white arrowheads in Fig 2C) are precisely co-located with the region corresponding to the generation site of V_1ct_, which encompass about 15 % of the fish body at the transition point (white upward arrow in Fig 2C) where the rostral innervation of electrocytes of the dorsal tube of the electric organ is lost, and consequently the region where the sharp negative component V_2_ ends and V_1ct_ occurs (Fig S1 Rodriguez-Cattáneo et al., 2008, 2013).

**Fig. 2.**
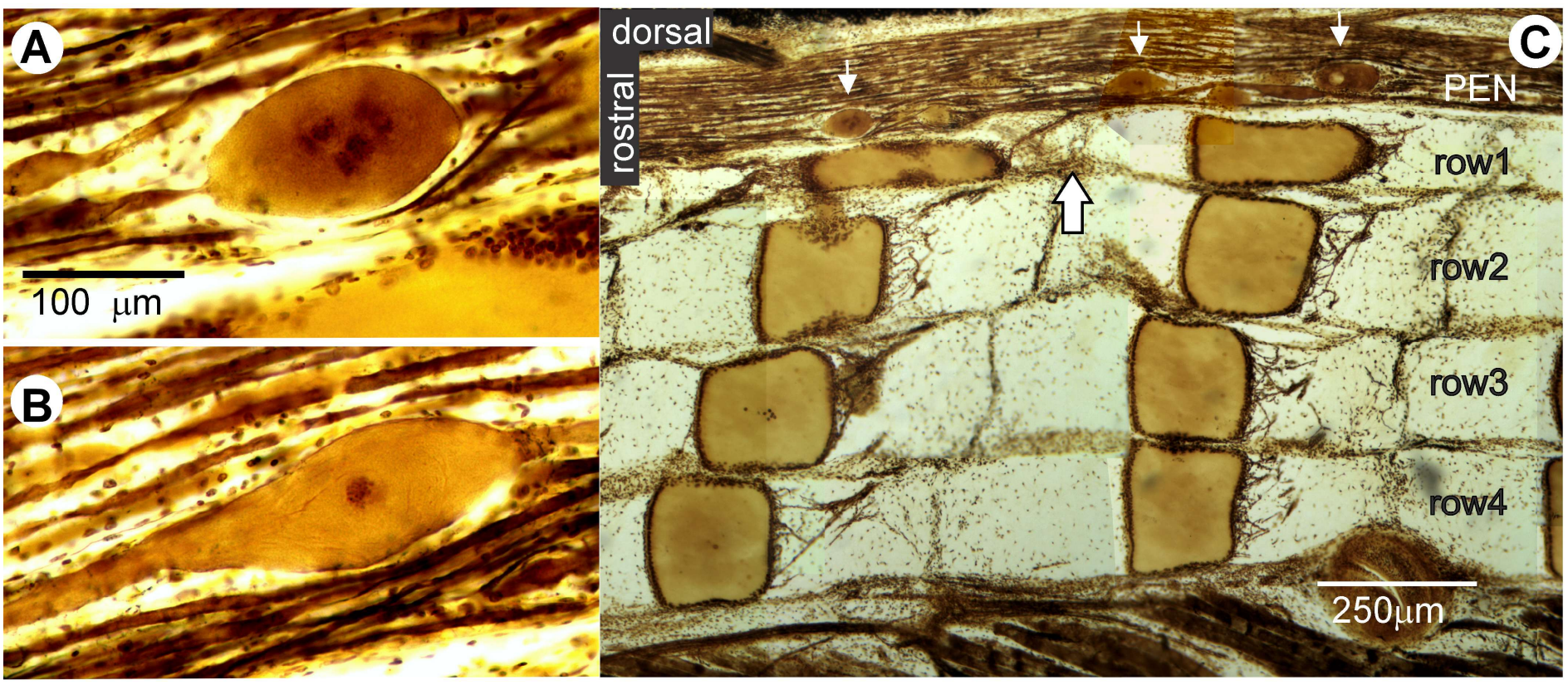
Anatomical evidence of the neurogenic nature of V_1ct_. A and B). Ovoidal axonal enlargements within the posterior electromotor nerve of *G. sylvius.* (Cajal -De Castro silver impregnation, *(24)*), C) Parasagittal section of the body of *G. sylvius,* encompassing the posterior electromotor nerve (PEN) and the electric organ (EO) at the transition point (upward white arrow) between doubly and singly caudally innervated electrocytes within row 1. In doubly innervated electrocytes, the sequential activation of their rostral and caudal faces (Caputi et al., 1989), respectively generates a head-negative-positive sequence. (V_2_-V_3_ Fig. S1) Caudally, the electrocytes of the dorsal tube are singly innervated on their caudal faces and generate the complex V_345_ (Rodriguez-Cattáneo and Caputi, 2009). The small white arrowheads denote several enlargements of axonal fibers similar to those shown in A and B within the PEN at the central-caudal transition.

### A simplified but realistic model account for exploratory and communication waveforms

The exploratory and communication waveforms recorded at the rostral pole of the emitter and conspecific receiver respectively were qualitatively reproduced in both species using a previously developed finite element model (Caputi et al., 1998). This simulation consisted of a lattice network representing the space as a set of resistive cubes mimicking the water and the fish’s body. Electrogenesis was simulated as voltage sources in series with the corresponding resistance located inside the cubes. Modeling results obtained when an electromotive pattern calculated out of previously published material (Rodríguez-Cattáneo et al., 2008, 2013, Fig S1) was applied to a series of nodes along the simulated fish body. The calculated fields of potential match the experimentally recorded head to tail differences of potential and the local fields. The model results were tested against the fields recorded at the foveal regions (Castello et al., 2000) of both species. Simulations reproduce the experimental measurements of the self- and allo-generated stimuli at the perioral region, where an electrosensory fovea has been described (Fig. 3). Pearson’s correlation analysis between the experimental recordings (top traces in Fig. 3A-D for *G. carapo* and G-J for *G. sylvius*) and the corresponding simulations (bottom traces) at the fovea of an isolated fish of each species yield correlation coefficients of r=0.94 and 0.97 for *G. carapo* and *G. sylvius,* respectively. For simulations of the local field at the foveal region of a receiver fish, these coefficients were respectively r=0.76 and 0.98 when the conspecific is oriented in parallel, and r=0.85 and 0.98 when it was oppositely oriented (N=171 for every correlation). The smaller values observed in the conspecifics in the case of *G. carapo* are in part due to the presence of oscillations emitted by the electroreceptors in experimental recordings (Castelló et al., 2000; Aguilera et al., 2001).

**Fig. 3.**
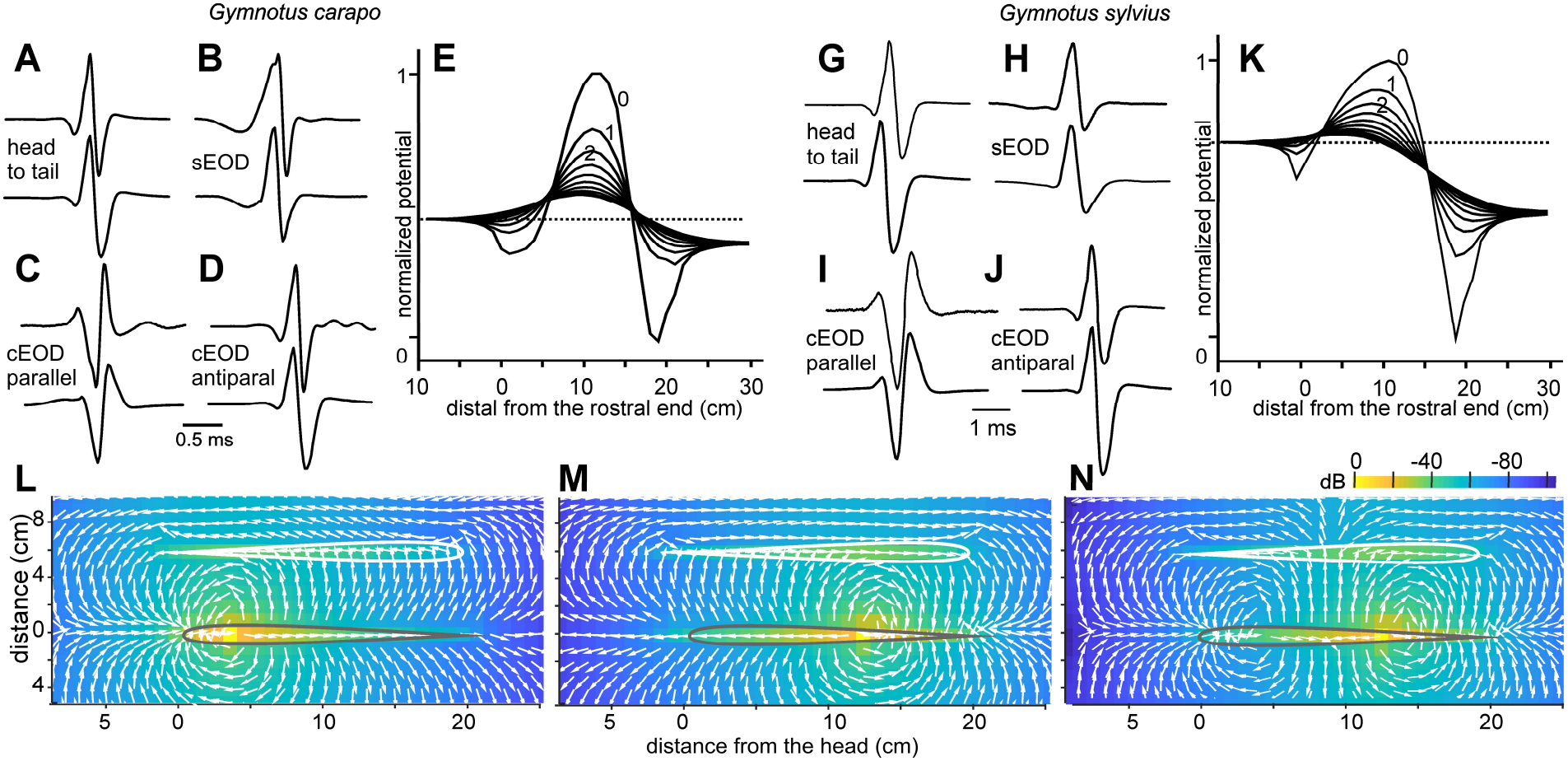
A simplified model accounts for the perceived waveforms. A-D) correspond to the field waveforms experimentally recorded (top traces in each panel) or simulated (bottom traces in each panel) for *G. carapo,* G-J) corresponds to similar results obtained in *G. sylvius*. E and K) Potential along subsequent lines parallel to the fish body axis at the time of coincidence between V_1r_ and V_1ct._ The trace marked as 0 corresponds to longitudinal axis of the body. The other traces correspond to potentials subsequently separated by 1 cm on the fish side. Note in all cases the difference of potential between the rostral (referenced by the dotted lines) and caudal extremes of the traces. L-N) L local current density for a pair of fish positioned one at the center of the tank and the other distant 6 cm in antiparallel orientation. The norm in decibels relative to the maximum value is represented as a colormap, while the arrows indicate the direction of the current density.

The spatial distribution of the potential, modeled at the time of V_1ct_ shows the presence of a rostral and a caudal “well of potential” corresponding to the current sinks of V_1r_ and V_1ct_, respectively (Fig. 3E and K and Movie S1). Although the current flow along the longitudinal axis is centripetal relative to the fish, the caudally generated currents prevail at long distance due to the asymmetrical funneling passively implanted by the fish’s body. Thereby, accounting for the P_-1_ component observed in the head-to-tail recording (dotted lines in Fig. 3E and K and Movie S1). In the central region of the body, the sources of both components converge, generating a ridge within the potential field and a central efflux of current.

This multiplexing mechanism have a physical explanation in the tapered shape of the fish’s body (Caputi and Budelli, 1995). Because of somatic tapering, the ratio of internal longitudinal conductivity to dermal efflux conductivity exhibits a progressive increase in the rostral direction and a corresponding decrease caudally. This anatomical asymmetry imposes substantial resistance to caudal current flow for sources localized in the abdominal region of the electric organ, while simultaneously facilitating the rostral propagation of currents originating from caudal sources. Given its superior electrical conductivity relative to the surrounding aqueous medium, the fish’s body functions as a spatial filter, effectively channeling caudally generated currents toward the cephalic region. These currents are partitioned into longitudinal components and those that close the circuit across the integument, the latter of which may be further facilitated by the proximity of a conspecific’s conductive body. Conversely, the caudal flow of currents initiated from abdominal sources is reduced resulting from their concentration around the head, and have a restricted effective range. This spatial filtering process is most relevant for the two early simultaneous components of opposite polarities that originate in distinct regions of the fish’s body and determines a greater attenuation of the myogenerated V_1r_ at the fovea of a conspecific. By the same reasons, V_1r_ overcomes the neurally generated V1_ct_ at the fish’s own foveal region.

An even simpler version of the model was used to illustrate these effects by using one or two electromotive forces positioned either in the abdominal or mid-caudal or in both regions of a simulated conductive body when a second fish body is placed into the scene (Fig.3 L-N). These results substantiated the hypothesis that the currents generated by abdominal sources (V_1r_) prevail within the peri-cephalic area, attenuate caudally and poorly reach the other fish, whereas those generated by mid-caudal sources (as V_1ct_) flow along the body and derived to the body of the second fish. This process is the most effective when distance between both fish increases (as indicated by the larger P_-1_ in the head to tail) and in antiparallel orientation.

The relevance of this signal separation mechanism arises from the ability of the electroreceptors at electrosensory fovea to encode the time course of the stimulus. At the fovea of the emitter fish is responsible for object impedance evaluation (Aguilera and Caputi, 2003; Rodriguez-Cattáneo et al., 2017; Caputi and Aguilera, 2019) while at the fovea of a conspecific the waveform signals for species and sex *(9, 28).* Thus, the differential encoding of foveal stimulus waveforms allows pulse Gymnotiformes to differentiate self-generated signals from allo-generated messages (Waddell and Caputi 2020b). Furthermore, the asymmetry between allo-generated signals utilize cues regarding conspecific head-to-tail orientation (Waddell and Caputi 2020a, 2021). The distinct differences in the electric fields produced by varying relative orientations facilitate a preferential approach toward conspecifics in an antiparallel orientation, a behavior previously documented in other pulse-type Gymnotiformes (Curtis and Stoddard, 2003). Such signal identification is critical for preventing maladaptive mating events.

This article concludes that the *carapo* clade of Gymnotidae exhibits a combination of neural and myogenic forms of electrogenesis which synergistically potentiate a previously described waveform multiplexing mechanism (Aguilera et al., 2001). This hybrid electrogenic mechanism and the passive filtering implemented by the body assures the generation of the typical P_-1_ component of *carapo* clade (Crampton, 2006). This does not alter the relative constancy of the exploratory carrier at the fovea (dominated by the slow negative V_1r_) observed in most *Gymnotus* species (Rodriguez Cattaneo et al., 2013). Rather than being inefficient this counteraction increases the efficiency of the mechanism for separating self- from allo-generated signals. This phenomenon may represent an example of the general concept of escape from adaptive conflict ( Des Marais and Rausher, 2008), in this case between sensory signals expressed at system rather than at molecular level. Although convergently expressed in Apteronoptidae, this *ex-novo* emergence of a neural electrogenesis mechanism facilitates the diversification of species-specific communication signals across the genus.

## Supporting information

Movie S1. Normalized potential field along a horizontal plane intersecting the fish

## Acknowledgments

All experiments and computational analysis were performed at the Department of Integrative and Computational Neurosciences, Instituto of Investigaciones Biológicas Clemente Estable, Montevideo, Uruguay. Authors thank to Drs. Kirsty Grant, and James Albert for their valuable comments on the manuscript and to Dr. W.G.R. Crampton for the collection and identification of the specimens from which experimental data were obtained and the administration of the NSF grant mentioned below.

## Funding

Programa de Desarrollo de las Ciencias Básicas, Uruguay (AAC, ARC and PAA)

National Science Foundation Grant 0614334 (AAC, J. Albert, N, Lovejoy and WGR Crampton)

Sistema Nacional de Investigadores (AAC, PAA)

Comision Sectorial de lnvestigacion Cientifica Universidad de la República (MN, BP)

## AI statement

AI was only used for English edition and orthography correction.

## Author contributions

Conceptualization: AAC, PAA

Methodology: AAC, PAA, ARC, MN

Investigation: AAC, PAA, ARC, MN, BP

Visualization: AAC, MN

Software: AAC, MN

Funding acquisition: AAC, PAA, ARC, MN, BP

Supervision: AAC

Writing – original draft: AAC, PAA

Writing – review & editing: AAC, PAA, ARC, MN

## Data, code, and materials availability

All data, codes, and materials used in the analysis are available to any researcher for purposes of reproducing or extending the analysis. These materials are deposited in our institutional repository (redi.anii.org.uy/jspui/mydspace) at the National Agency for Research and Innovation (ANII)

**Movie S1. Normalized potential field along a horizontal plane intersecting the fish.** The surface plot illustrates the field of potential. It was calculated using the model. The image depicts the electric potential as a function of its location in a horizontal plane passing through the middle of the fish. The video starts with the rostral region of the fish looking at the observer (45 degrees on the left). Note the two potential wells; the shallow one (colored in light blue) is around the rostral pole of the fish It corresponds to the sink generated by the local prevalence of rostral the rostrally generated V1_r_. The deeper one (colored in darker blue) is around the tail region. It corresponds to V1_ct_. The currents from both sources converge on the central region of the fish giving a positivity colored in orange. Note that, although the absolute value of potential is irrelevant, the value of potential at the rostral border of the surface is higher than the value at the caudal border. This difference of potential corresponds to the positivity observed at this time of the EOD in the head to tail recordings commonly used in taxonomical studies.

---

**Fig. S1.**
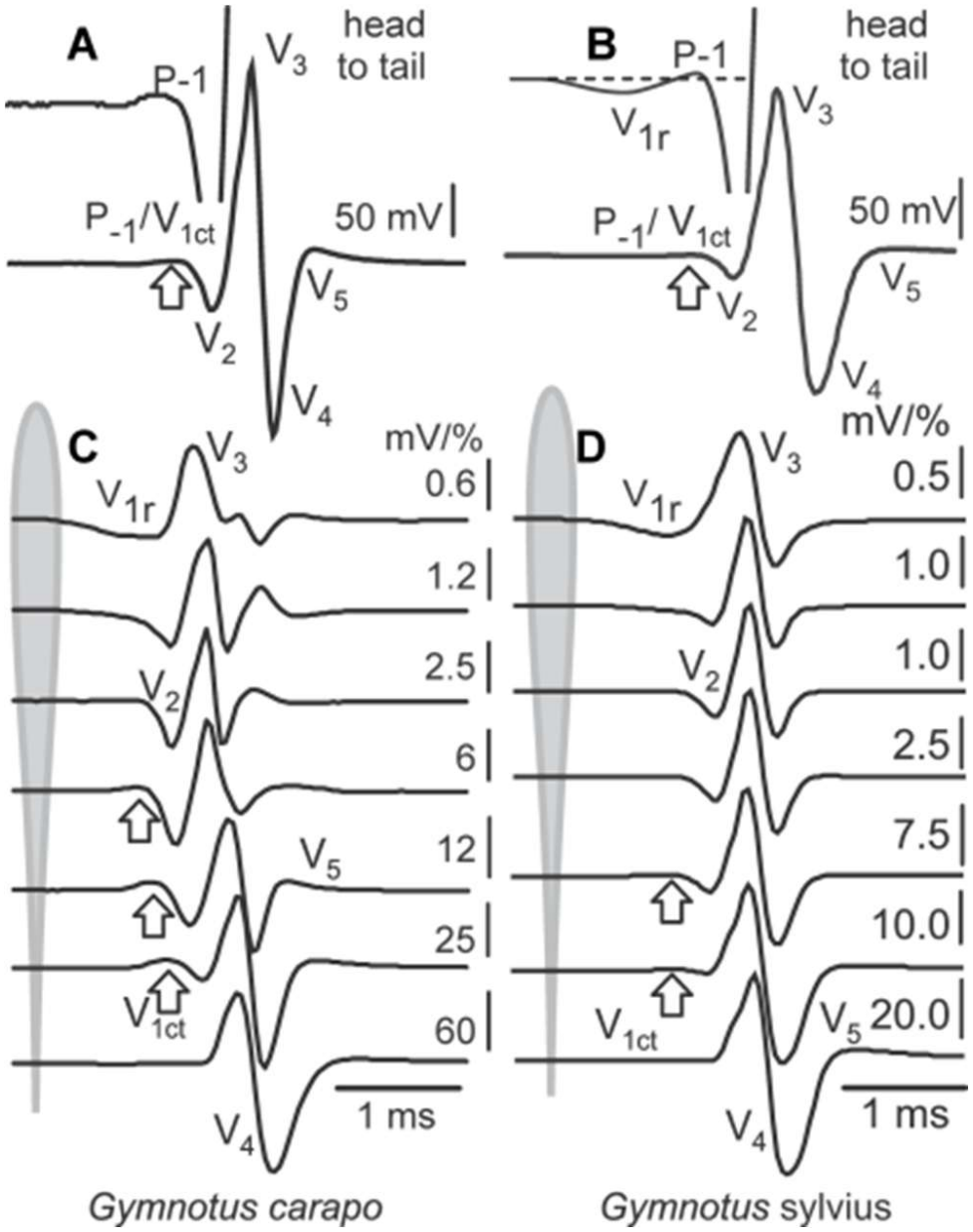
Some Gymnotus shows a typical positive component preceding the large trifasic complex of the EOD. A and C) Data from *G. carapo.* B and D) Data from *G. sylvius.* A and B) head-to-tail recordings of the EODs from two fish of each species. The amplified recordings show the self-generated EOD at the emitter’s foveal regions. C and D) Patterns of electromotive force. A recall of the nomenclature is on the side of each component). The arrow pointing up indicates the positive component (termed V_1ct_ or P_-1_). Figure constructed with data from Rodriguez Cattaneo et al. (2008, 2013).

